# Marchena Lava Lizards (*Microlophus habelii*) Fail to Discriminate Conspecific from Heterospecific Bobbing Displays as Performed by Lizard Robots

**DOI:** 10.64898/2026.12.04.771420

**Authors:** David L. Clark, Joseph M. Macedonia, Carlos A. Valle, Michael J. Fox, John W. Rowe

## Abstract

Discrimination of conspecifics from heterospecifics is crucial in the social contexts of mate choice and intrasexual competition. In many lizard taxa, the structure of bobbing displays provides a reliable means for individuals to make this discrimination. It often is assumed that selection for conspecific display recognition (CDR) will be strong in communities of sympatric congeners, whereas selection for CDR should be relaxed in species that have evolved in isolation, such as the Galápagos Lava Lizards (*Microlophus*: Tropiduridae). Previously we have tested this proposition using lizard robots programmed to perform species-specific “signature” bobbing displays. Results have shown that some Lava Lizard species (*M. indefatigabilis* and *M. albemarlensis*) possess CDR whereas others (*M. grayii* and *M. bivittatus*) fail to exhibit such recognition. The experimentally determined presence of CDR only in *M. indefatigabilis* and *M. albemarlensis* is consistent with ancestors of these two species being in secondary contact via a land bridge during Pleistocene sea level minima. In the present study we extend our research to the Marchena Island lava lizard, *Microlophus habelii*. We predicted that, like its sister species *M. bivitattus*, *M. habelii* would fail to exhibit CDR in response to robot-performed conspecific signature displays. In two experiments, 3-D printed lizard robots were painted to resemble *M. habelii* adult males and were programmed to execute signature displays of *M. habelii* (both experiments), *M. bivitattus* (Experiment 1), and *M. occipitalis* (Experiment 2) – the sister species to *M. habelii* and *M. bivittatus* on the South American mainland. Adult male subjects received pairwise trials in which they witnessed three minutes of a robot performing one species’ displays, followed by three minutes of an alternative species’ displays. To control for order effects, the presentation sequence of the two stimuli was alternated (“counterbalanced”) with each subject. Trials were scored for the number of signature displays performed in response to the robotic stimuli, and a “composite response score” was calculated from seven behaviors and postures that were assigned specific point values. Results in both experiments failed to reveal evidence of CDR, regardless of response measure, as predicted for species that evolve in complete isolation from congeners.

---

Discrimination of conspecifics from heterospecifics in female mate choice and male-male competition can be facilitated by species-specific displays. As reduced seasonal reproductive success or injury can have lifetime fitness consequences (Tinghitella et al. 2018), conspecific display recognition (CDR) provides a mechanism for individuals to avoid interspecific matings and agonistic interactions with heterospecifics (Clark et al. 2015). Moreover, CDR can be achieved at a distance without physical contact. We therefore anticipate CDR to be prominent in communities of congeners, where the need to distinguish conspecifics from heterospecifics may be magnified (Echelle et al. 1971; Williams and Rand 1977; Lemmon 2009).

In field research where robotic lizards have been used to test for CDR, results have been inconsistent among different congeneric communities. For example, *Anolis grahami* is sympatric with multiple congeners in its native Jamaica as well as in its naturalized population on Bermuda. When *A. grahami* has been tested for CDR with lizard robots, subjects exhibited a greater number of “signature displays” (Stamps and Barlow 1973; Jenssen 1977) and/or dewlap pulses in response to conspecific displays than to heterospecific displays (Macedonia et al. 2013, 2015). In contrast, *Anolis gundlachi* on Puerto Rico, which also is sympatric with numerous congeners, failed to discriminate conspecific from heterospecific (*A. grahami*) signature displays, despite the highly realistic appearance and performance of the robots (Ord and Stamps 2009). Thus, CDR seems unlikely to evolve and persist solely due to sympatry with congeners (Ord and Stamps 2009). Conducting similar experiments with a broader range of lizard taxa (e.g., Erudaitius et al. 2025) may reveal why CDR is present in some species but not in others.

The Galápagos Lava Lizards are an interesting group in which to test for CDR. These lizards comprise a small clade of sexually dimorphic, territorial iguanians in the genus *Microlophus* (Family: Tropiduridae). Lava Lizards are partitioned phylogenetically into Western (7-9 species) and Eastern (2 species) radiations, with each radiation being founded by a different South American congener (Kizirian et al. 2004; Benavides et al. 2009; Torres-Carvajal 2024). Evidence suggests that all Lava Lizard species evolved allopatrically and no two species currently are sympatric (Kizirian et al. 2004; Benavides et al. 2009).

Contrary to expectation, two Lava Lizard species, *M. indefatigabilis* on Santa Cruz Island (Clark et al. 2015) and *M. albemarlensis* on Isabella Island (Clark et al. 2016), exhibit CDR. We have suggested previously that CDR in these species could be explained by reinforcement through secondary contact, as has been argued elsewhere for *Anolis* (Jenssen and Gladson 1984; Lambert et al. 2013). On at least four occasions over the past ∼615 ky, sea levels have been sufficiently low (120-130 m below present levels: Bintanja et al. 2005; Ali and Aitchison 2014) to readily expose a land bridge between Santa Cruz and Isabella (see paleobathymetric map in Geist et al. 2014: their Fig. 8.6). By contrast, Lava Lizard species for which we have failed to show CDR (*M. grayii* on Floreana and *M. bivitattus* on San Cristóbal) inhabit islands that remained isolated during Pleistocene glacial maxima (Geist et al. 2014; Clark et al. 2016). In sum, results from our Lava Lizard robot experiments (Clark et al. 2015, 2016), together with genetic (Benavides et al. 2009), paleobathymetric (Geist et al. 2014) and sea level (Bintanja et al. 2005, Ali and Aitchison 2014) data, support our hypothesis that CDR was lost early in the radiations of Lava Lizards and evolved again only under selection for conspecific-heterospecific discrimination in secondary contact (Clark et al. 2016).

In the present study we use conspecific lizard robots to further test our hypothesis by investigating CDR in the Marchena Lava Lizard, *M. habelii* – the sister species of *M. bivittatus*. *Microlophus habelii* and *M. bivittatus* comprise the small Eastern radiation of Lava Lizards, which is the sister group to *M. occipitalis* on the west coast of Ecuador (Kizirian et al. 2004; Benavides et al. 2009). Although *M. occipitalis* exhibited strong CDR in response to robotic presentations of conspecific and heterospecific signature displays (Clark et al. 2015), *M. bivittatus* showed no equivalent evidence of CDR (Clark et al. 2016). Thus, we predicted that *M. habelii*, which is derived from an ancestral population of *M. bivittatus* on San Cristóbal (Benavides et al. 2009; Clark et al. 2016), also would not exhibit CDR.

## Materials and Methods

### Subjects and Study Area

*Microlophus habelii* occurs only on Isla Marchena, a small uninhabited island (approx. 180 km^2^) in the Galápagos archipelago (Arteaga et al. 2019). Adult males exhibit a uniformly gray or brownish-gray body coloration, a diffusely reddish gular area often grading into a pale reddish ventrum, 2-3 somewhat diffuse black epaulets on each shoulder, and grayish-white dorsal spines (Fig. 1a). On Marchena, some males exhibited an atypical color pattern that appeared intermediate between the generally muted coloration of *M. habelii* and the more conspicuous appearance of *M. bivittatus* (Supplemental Image 1, available online).

**FIG. 1.**
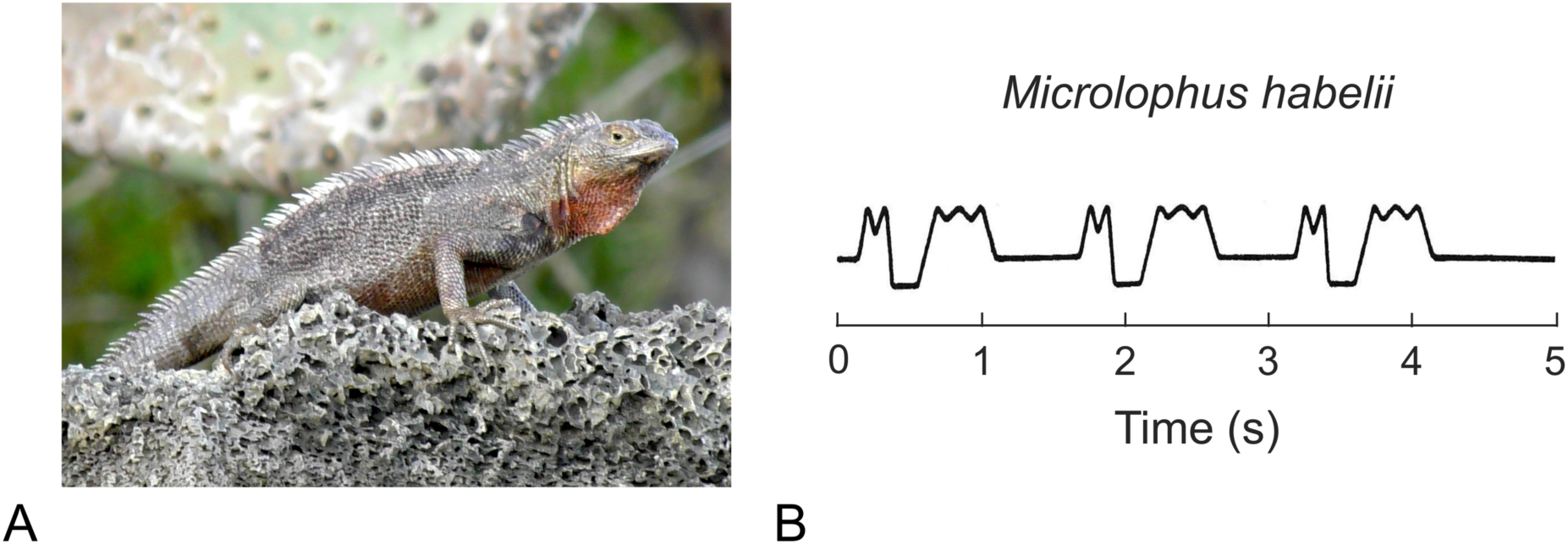
(A) *Microlophus habelii* adult male. (B) Display action pattern (DAP) graph of an *M. habelii* signature display volley that contains three displays (modified from Carpenter, 1966).

Our study area consisted of an approximately 500 m section of Playa Negra (longitude: –90.5105, latitude: 0.30222; datum WGS84): a black sand beach of the coastal zone of Marchena. The sand beach, of basaltic origin, extends between the ocean and a low coastal dry forest of the island’s arid zone. Lava rocks are scattered throughout the beach and form rocky outcrops at the ecotone between the coastal and arid zones. Vegetation on the beach is mostly *Ipomea pres-caprae* that forms a sprawling ground cover. Dominant tree species of the arid zone along Playa Negra include Palo Santo (*Bursera graveolens*) and Galápagos Croton (*Croton scouleri*), and low shrubs include Darwin’s Cotton (*Gossypium darwinii*) and Saltbush (*Cryptocarpus pyriformis*). Opuntia Cactus (*Opuntia helleri*) also were common in the low arid zone forest.

As measured by HOBO Pendant MX Water Temperature Data Loggers (HOBO Data Loggers, Bourne, MA, USA), recorded maximum temperatures of microhabitats frequently used by lizards were not excessively high (on tree branches at 45 cm above the substrate: mean = 40.2 ± 4.4 °C, min – max = 30.5 – 43.97 °C, *n* = 1152; on shaded substrate: mean = 42.8 ± 4.5 SD, 35.5 – 47.5 °C, *n* = 864), which overlapped with the preferred body temperature range of *M. bivittatus* (36 – 40 °C; Rowe et al., 2020). However, temperatures of microhabitats in direct sunlight were comparatively high (lava rock surface: mean = 50.0 ± 6.1 °C SD, 40.6 – 58.3 °C, *n* = 1296; on sand: mean = 53.9 ± 6.8 C, 42.4 – 62.5 °C, *n* = 1296). Sand temperatures during the study period (3 March – 12 March 2026) made the completion of trials difficult: most trials initiated had to be abandoned, as subjects would emerge from protective vegetative cover only for brief periods before retreating back into cover. Time periods for conducting trials necessarily were limited to 0700 – 1000 h in the morning and 1600 – 1800 h in the afternoon. To increase the probability that subjects would remain visible throughout a trial, we reduced the duration of “half-trials” (i.e., presentation of one stimulus) from six minutes (Clark et al. 2023) to three minutes.

### Robot Construction

Lava Lizard models were created using 3D modelling software (Meshmixer v3.5, Autodesk, Inc., San Francisco, CA) and modifying the scanned image of a juvenile bearded dragon. Models were scaled to an SVL = 84 mm, which is close to our sample mean (87.2 ± 18.1 mm, *n* = 6), and were 3D printed with a Prusa i3 MK3 3D printer. A TPU print filament (NinjaTek Inc., NinjaFlex^®^ 1.75 mm filament) facilitated model flexibility to achieve bobbing display movements. The models then were painted using digital images of adult male *M. habelii* (e.g., Artega et al. 2019) for reference.

Models were attached to a metal plate that was fastened with screws to an opaque (painted brown) plastic box (25 L × 15 W × 10 H cm: Fig. 2). A HiTec HS-225BB Mighty Mini servomotor (HITEC RCD USA, Inc.) was secured inside the box. The servomotor was attached to the lizard model with a short metal pushrod, and an Arduino^®^ Uno R3 programmable computer board inside the box controlled the servomotor. The robotic lizard system was powered with a 9v-2ADC Li-ion battery (SHANQIU Mini UPS, Model FX 5-12, Shenzhen Feixing Technology Co., Ltd). Robot displays were activated remotely via an on/off switch (Fig. 2) that was attached to a 3 m long extension wire.

**FIG. 2.**
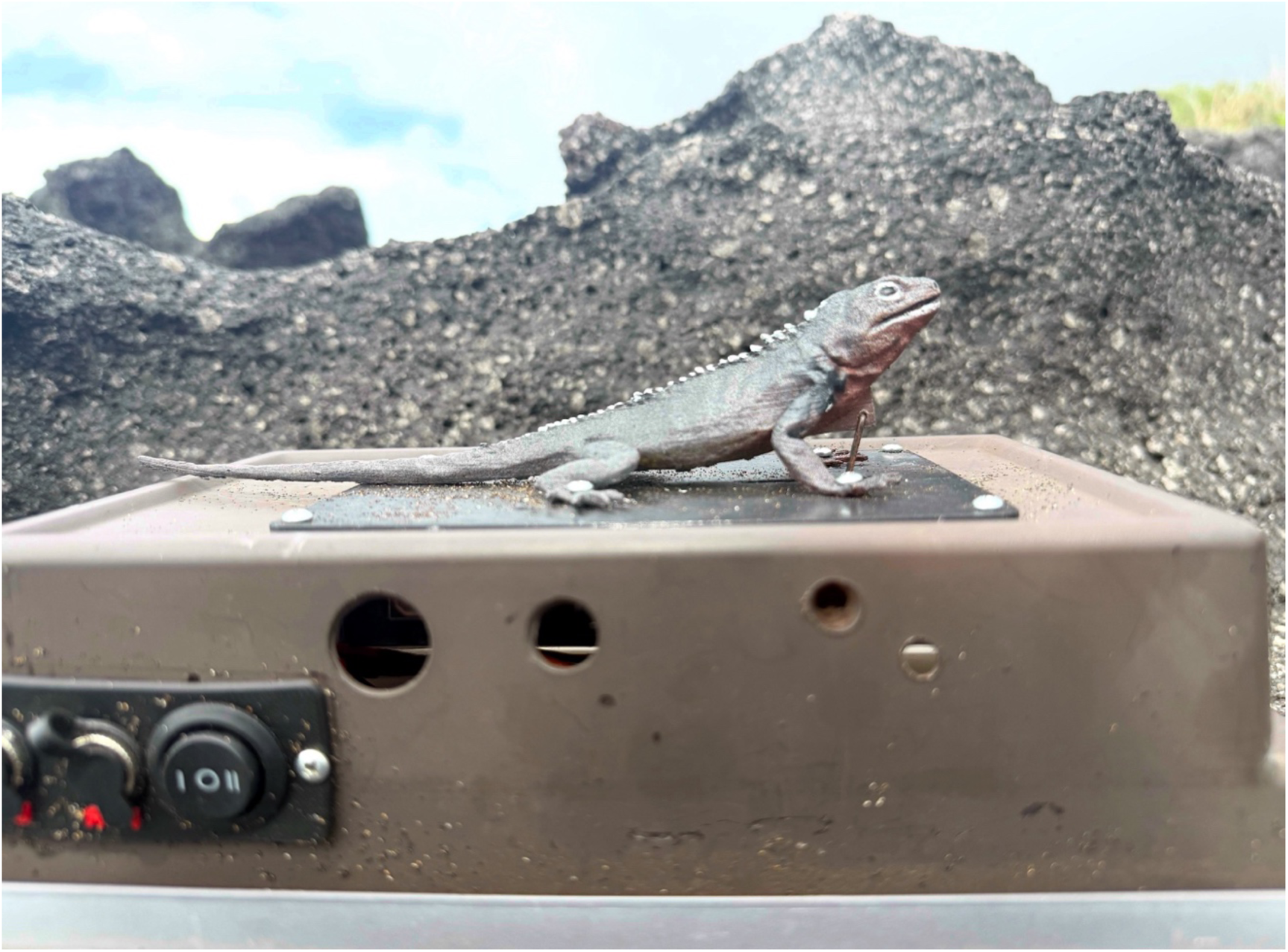
*Microlophus habelii* robot and mechanical/electrical housing, shown against a lava rock outcrop background on Marchena Island.

### Robot Display Programming

A bobbing display sequence was created as a volley (i.e., series) containing one of three Lava Lizard species’ signature displays: *M. habelii*, *M. bivittatus*, or *M. occipitalis* (Fig. 3). Each display lasted 1.0 s followed by a pause of 4.0 s. A longer pause of 19s followed the final display of each volley. The entire display sequence lasted 30 s, and the presentation cycle continued for the duration of a 3-minute half-trial.

**FIG. 3.**
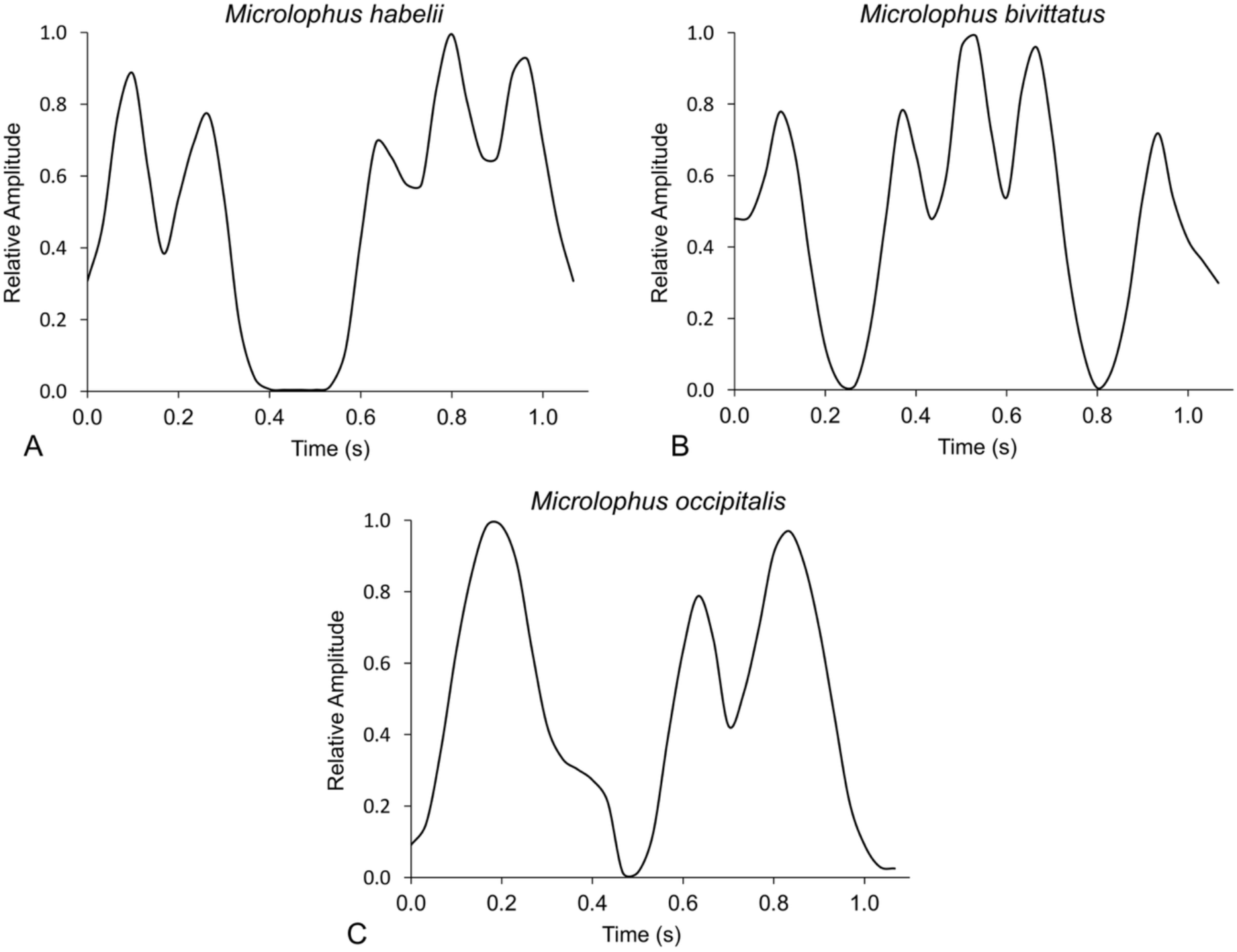
Display action patterns (DAPs) plotted from an *M. habelii* robot performing (A) an *M. habelii* signature display, (B) an *M. bivittatus* signature display, and (C) an *M. occipitalis* signature display.

### Robot Presentation Protocol

We searched for adult male subjects (visual estimate of ≥ 65 mm SVL) by walking along the lava sands and scrubby beach habitat. When a potential subject was detected, we positioned a robot 1 – 3 m distant from the subject and parallel in body orientation. If the subject did not flee during the setup period (∼2 – 3 min), a trial began by initiating the robot’s display sequence from a hand-held remote connected to the Arduino control board. At the three-minute mark, the second stimulus sequence was triggered and continued to the end of the six-minute trial. All subjects received a single, paired-stimulus trial. To reduce the probability of order effects, the species’ signature display that was presented first was alternated with each subject. We avoided testing subjects more than once by continuously moving to new locations to conduct trials.

### Data Acquisition: Bobbing Displays

Subjects’ trials were recorded with a Panasonic HC-WX970 WiFi camcorder mounted on a tripod. Video files were saved and compressed as MP4 files in QuickTime Player (v10.5, Apple Inc., Cupertino, CA). Trial videos then were imported into the Vernier Video Analysis program (v3.0, Vernier Science Education, Beaverton, OR, USA). Frame-by-frame coordinates of vertical head motion were obtained by positioning the cursor over a subject’s eye, as viewed on a video monitor, and clicking a computer mouse. These motion coordinates were exported to Microsoft Excel (v16.114, Microsoft Corporation, Redmond, WA). Prior to making time (x-axis) and amplitude (y-axis) measurements of bobbing display responses, vertical head motion coordinates were standardized to an amplitude scale of 0-1 (see Macedonia et al 2023 for details). This conversion allowed all bobbing displays to be measured on the same amplitude scale regardless of the distance between the video camera and the subject.

### Data Acquisition: Composite Response Score

In response to our robotic stimuli, subjects exhibited several aggressive or apparent information-seeking behaviors in addition to bobbing displays. To quantify these responses, we created a ranked scale in which various behaviors were assigned specific point values (Table 1). From this scale, a subject’s “composite response score” (CR score: Clark et al. 2023) was derived as follows. In a half-trial (i.e., exposure to one of the two stimuli), a subject’s CR score equals the sum of point values accrued for different displays, with the restriction that each display type is counted only once (Clark et al, 2023). For example, if a subject exhibits tail wriggling/lashing (2 points), gular expansion (3 points) and lateral presentation (4 points), it’s CR score is 2+3+4 = 9, regardless of how many times the example displays are performed in a half-trial. Constraining CR scores to exclude repetitions of behaviors provides a simple index that adequately summarizes a subject’s escalating aggression in response to a territorial intruder (i.e., the robot).

**Table 1.** Terms and response variables quantified in this study, including point values assigned to behaviors used in composite response (CR) score analysis (modified from Clark et al. 2023). Videos can be found in supplemental materials, available online.

| Term | Points | Definition |
|---|---|---|
| Display volley | --- | A cluster of bobbing displays, each separated in time by a brief pause (Fig. 1). |
| Signature display | --- | Species-specific bobbing display (Fig. 3; Videos 1, 2) as occurs in a diversity of lizard taxa<sup>1</sup>. |
| Two-Bob display | --- | Rapid “up-down-up-down” bobbing display performed just before locomotion in *M. habelii and M bivittatus* only (Clark et al. 2023: their Fig. 2d; Videos 1, 2). |
| Tongue-touch | 1 point | Subject briefly extends tongue and touches substrate potentially for vomeronasal analysis (Video 1). |
| Tail wriggle/lashing | 2 points | Slow wriggling to rapid whipping or lashing of tail back and forth (Video 1). |
| Rapid reorientation | 3 points | Swivel of body on the substrate in one or more rapid shifts of roughly 30–180 degrees (Video 1). |
| Gular expansion | 3 points | Outward expansion of gular sac via hyoid apparatus; common across lizard taxa (Videos 1, 2)<sup>2</sup>. Gular expansion not counted when occurring during a signature display, which is common. |
| Displacement jump | 4 points | Displacement of body from substrate in an abrupt, exaggerate manner, with one or more feet briefly leaving the ground (Videos 1, 2). |
| Lateral presentation | 4 points | Reorientation of the body specifically to maximize lateral view by opponent. Compression of the sides and elevation of stance likely make subject appear larger and more formidable (Video 1). |
| Challenge display | 5 points | Simultaneous lateral compression and gular expansion while performing a signature display with a strongly arched back<sup>3</sup> (Video 1). |

<sup>1</sup> Jenssen 1977; <sup>2</sup> Ord et al. 2015; <sup>3</sup> Carpenter 1966.

### Statistical Analysis

We used the Wilcoxon Matched Pairs Signed Ranks test to compare subjects’ signature display frequencies and CR scores in response to conspecific and heterospecific robot displays. We also tested for potential order effects in presentations, i.e., whether subjects displayed more to the first or second stimulus in the pair of stimuli.

## Results

In Experiment 1 subjects did not produce more signature displays in response to robot-performed *M. habelii* signature displays than to *M. bivittatus* signature displays (*W* = 16, *P* = 0.779, *n* = 12 [corrected for ties: *n* = 8], Fig. 4a). Likewise, we detected no difference in the frequency of subjects’ signature displays to the first versus second stimulus presented (*W* = 8.5, *P* = 0.352, *n* = 12 [corrected for ties: *n* = 7]). Composite response scores also did not differ by treatment (*W* = 17.5, *P* = 0.944, *n* = 12 [corrected for ties: *n* =8]; Fig. 4b). However, a significant order effect was detected for composite response scores: subjects exhibited larger CR scores to the first stimulus presented than to the second stimulus (*W* = 0, *P* = 0.012, *n* = 12 [corrected for ties: N=8]).

**FIG. 4.**
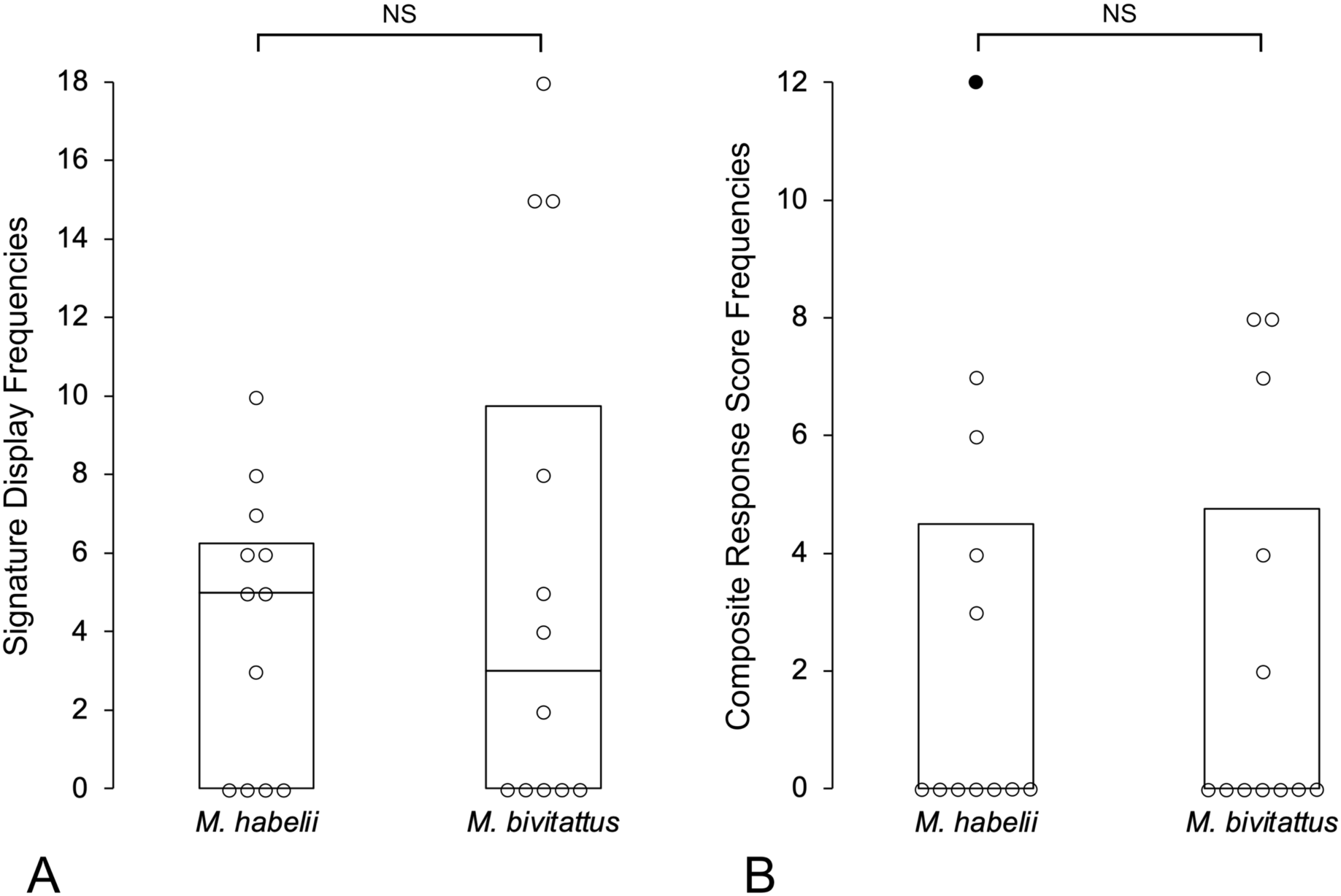
Boxplots showing *M. habelii* subjects’ responses to a robot with conspecific adult male appearance that performed signature displays of *M. habelli* and *M. bivittatus*. (A) Signature display frequencies from 12 subjects and (B) composite response scores from the same 12 subjects. Each subject’s response is represented by and open circle. Circles with the same value indicate the number of subjects that exhibited the same level of response. The filled circle in the composite response score frequencies indicates a maximum outlier. In each box plot, the interquartile range: IQR (central 50% of the data distribution) is contained within the box, and the horizontal line in each box represents the median value. The lower edge of each box is the 1^st^ quartile (25^th^ percentile), and the upper edge is the 3^rd^ quartile (75^th^ percentile). NS = not significant (*P* > 0.05).

In Experiment 2 subjects did not exhibit more signature displays to robot-performed *M. habelii* signature displays than to *M. occipitalis* signature displays (W = 33.5, *P* = 0.4, *n* = 18 [corrected for ties: *n* = 13]; Fig. 5a). Subjects did, however, respond with more signature displays to the first stimulus than to the second stimulus (*W* = 14.5, *P* = 0.03, *n* = 18 [corrected for ties: N = 13]). Composite response scores did not differ by treatment (*W* = 33.5, *P* = 0.23, *n* = 18 [corrected for ties: *n* = 14]; Fig. 5b), and no stimulus order effects were detected (W = 46.5, P = 0.705, *n* = 18 [corrected for ties: *n* = 14]).

**FIG. 5.**
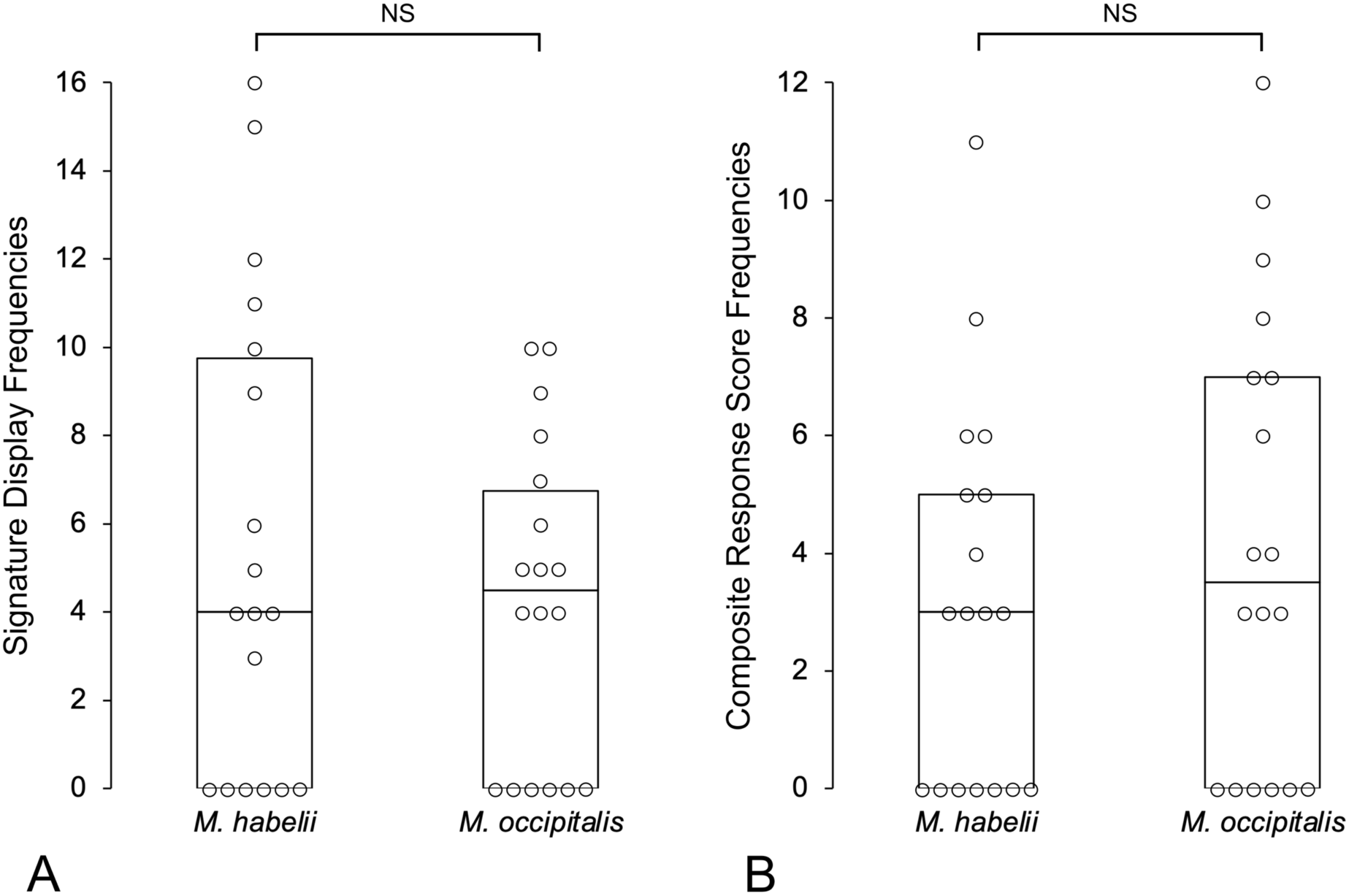
Boxplots showing *M. habelii* subjects’ responses to a robot with conspecific adult male appearance that performed signature displays of *M. habelli* and *M. occipitalis*. (A) Signature display frequencies from 18 subjects and (B) composite response scores from the same 18 subjects. Legend as in Figure 4.

## Discussion

In neither of our experiments did subjects provide evidence of conspecific signature display recognition. Unexpectedly, in Experiment 1 subjects’ responses revealed an order effect in the presentations, where the first stimulus elicited significantly larger CR scores than the second stimulus. Likewise, in Experiment 2, subjects performed significantly more signature displays in response to the first stimulus than to the second stimulus. One possible explanation for the observed order effects is that subjects habituated to the experimental protocol. Alternatively, diminished responses to the second stimulus could be evidence of a conflict between motivation to deter a conspecific intruder and managing heat stress on the hot black lava sands. For two reasons, we favor the latter explanation. First, subjects experienced harsher environmental conditions than those in our previous robot experiments with *Microlophus*, where we found no evidence of stimulus order effects (Clark et al. 2015, 2016, 2019, 2023). Second, trial durations in these prior studies were at least twice as long as those in the present work. Thus, the probability of subject habituation in our experiments with *M. habelii* seems likely to be low.

In sum, across our similarly designed robot-based tests with five Lava Lizard species, only two species have exhibited conspecific display recognition (CDR; Fig. 6). Our explanation for the presence of CDR in *M. indefatigabilis* and *M. albermarlensis* remains that, despite having evolved in allopatric isolation, the ancestors of these species may have been in secondary contact, perhaps repeatedly, during Pleistocene sea level minima (Clark et al. 2015, 2016). Our proposition of secondary contact is supported by paleobathymetric data (Geist et al. 2014), which indicate that a land bridge between the two species’ respective islands (Santa Cruz and Isabella) would have been exposed at least four times in the past 600+ kya (Bintanja et al. 2005; Ali and Aitchison 2014). As no evidence currently exists to suggest the possibility of a land bridge between Marchena and any other Galápagos island, we predicted that the experiments described herein would fail to reveal CDR in *M. habelii*. Last, we point out that predicting the absence of CDR is not a case of “asserting the null hypothesis”, given that our methodology has been shown to reveal CDR if it is present.

**FIG. 6.**
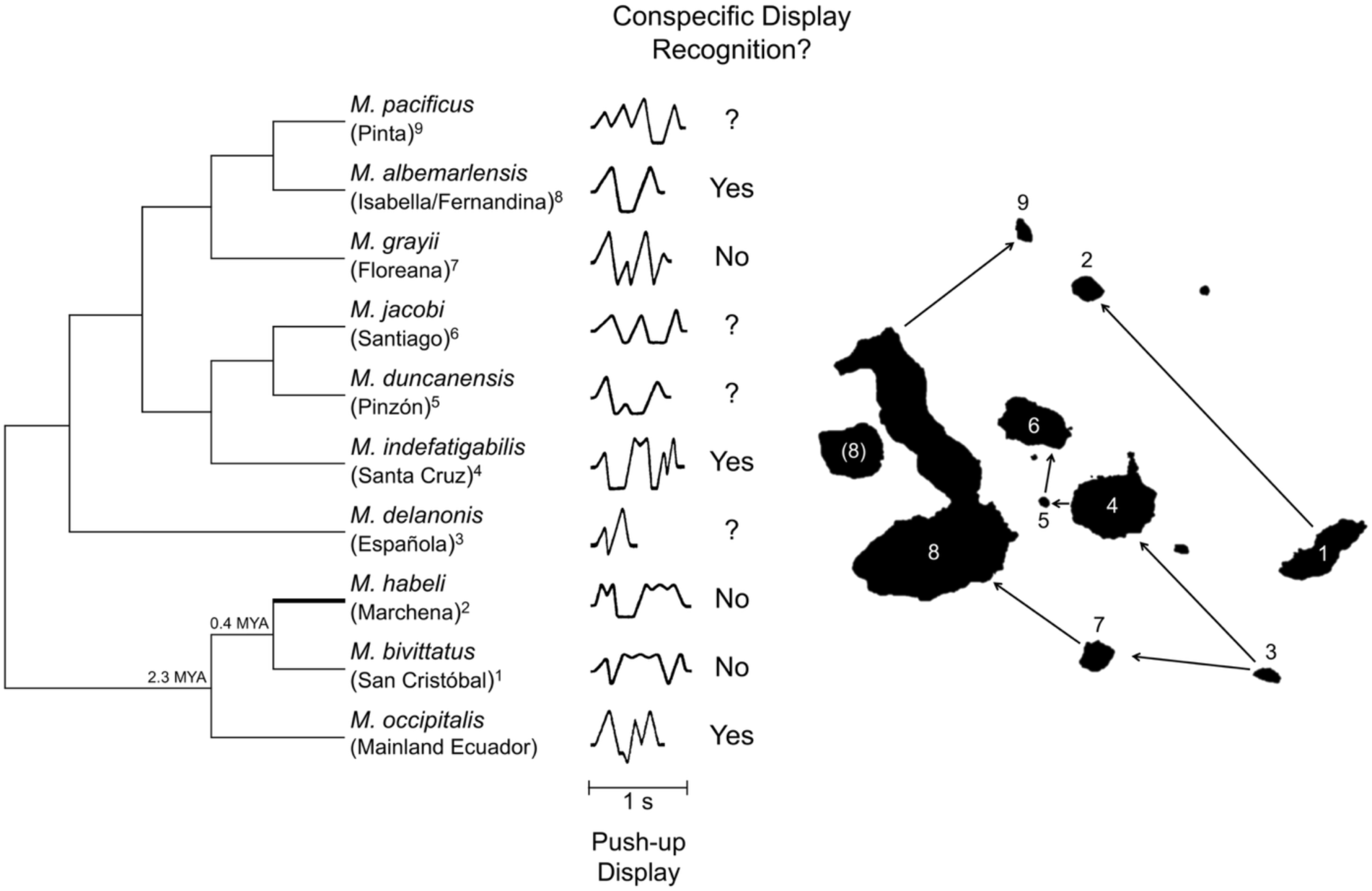
Phylogeny of the Galápagos lava lizards together with the sister species of the Eastern Radiation, *M. occipitalis*, from Ecuador. Display action patterns (DAPs) are modified from Carpenter (1966). The figure summarizes results from the present study as well as those of Clark et al. (2015, 2016). The thick branch for *M. habelii* indicates that this species was tested in the present study. Dates on branches at the bottom of the tree indicate timing of divergence in millions of years between *M. habelii* and *M. bivittatus* (0.4 MYA), and between this species pair and *M. occipitalis* (2.3 MYA). Divergence date estimates are from Benavides et al. (2009). Numbers on the Galápagos Islands map correspond to superscripts indicating island names in the phylogeny. *Microlophus albemarlensis* occurs on two islands, Isabella and Fernandina, which are denoted on the map as “8” and “(8)”, respectively. Arrows on the map depict colonization sequences proposed by Benavides et al. (2009).

## Future Directions

One direction for future research is to continue to test additional species of Lava Lizards for CDR, as at least four species remain to be examined (*M. pacificus*, *M. jacobi*, *M. ducanensis*, and *M. delanonis*: Fig. 6). We predict that none of these species will show evidence of CDR, given the likely absence of secondary contact with a congener. We acknowledge that discovery of CDR in any of the unstudied Lava Lizard species would challenge our explanation as to why CDR appears to be present only in *M. indefatigabilis* and *M. albemarlensis*.

A different issue worthy of future study concerns color pattern variation in male *M. habelii* as compared to its sister species, *M. bivittatus*. We find it intriguing that some male *M. habelii* exhibit coloration intermediate to typical *M. habelii* (Supplemental Image 1a) and *M. bivittatus* males (Supplemental Image 1c). Expression of ocelli-like epaulets (and two lateral whitish stripes) in individuals with an intermediate phenotype (Supplemental Image 1b) might result from an uncommon allele combination in color pattern genes retained from ancestral *M. bivitattus*. Alternatively, the occasional presence of ocelli-like epaulets in *M. habelii* may indicate a more recent arrival of *M. bivitattus* on Marchena than the original (successful) colonization. Although several ocean currents affect water movement in the Galápagos, excluding El Niño years the prevailing Humbolt Current runs Southeast to Northwest through the archipelago (Kizirian et al. 2004). If a vegetal raft carrying lava lizards or their buried eggs were to be separated from the San Cristóbal coastline during a tropical storm, in theory that raft could be carried directly toward Marchena on the Humbolt Current. A future genetics-focused study could provide insights into which of the two scenarios (i.e., a genetic polymorphism or repeated invasions of *M. bivittatus* on Marchena followed by hybridization with *M. habelii*) is more likely to have occurred.

## Acknowledgments

This study was conducted under research permit No. PC-54-25, granted by the Galápagos National Park GNP. Animals were studied in accordance with the Alma College IACUC standards protocol number 20291108. We thank Debora Rojas, of the GNP, for her support in the field. We are grateful to the Galapagos Science Center for its administrative and logistical support, and in particular Gabriela Bautista, Jessenia Sotamba, Anita Carrión, and J. P. Muñoz. All authors of this study observed guidelines and regulations as specified in the ASIH-HL-SSAR Guidelines for Use of Live Amphibians and Reptiles in Field Research. No animals were harmed or collected for this study.

## Description of Supplemental Pilot Experiment

Most lava lizard species exhibit a black shoulder patch (“epaulet”) that varies in size and shape among species, and that may or may not be contiguous with gular coloration (see Arteaga et al. 2019). In *M. bivitattus* males, the epaulet is bounded ventrally by a whitish band and often dorsally as well, such that the epaulet appears to be an ocellus (“eyespot”) with conspicuous brightness contrast (Supplemental Image 1c and Supplemental Video 3, available online). By comparison, in *M. habelii* the epaulet often is absent (Supplemental Image 1a); when present, the black area usually is not bounded by whitish ring. Nevertheless, some of our subjects resembled *M. bivitattus* in possessing defined shoulder ocelli-like epaulets as well as two lateral whitish stripes extending from the shoulder past the vent and onto the tail (Supplemental Image 1b).

**Supplemental Image 1.**
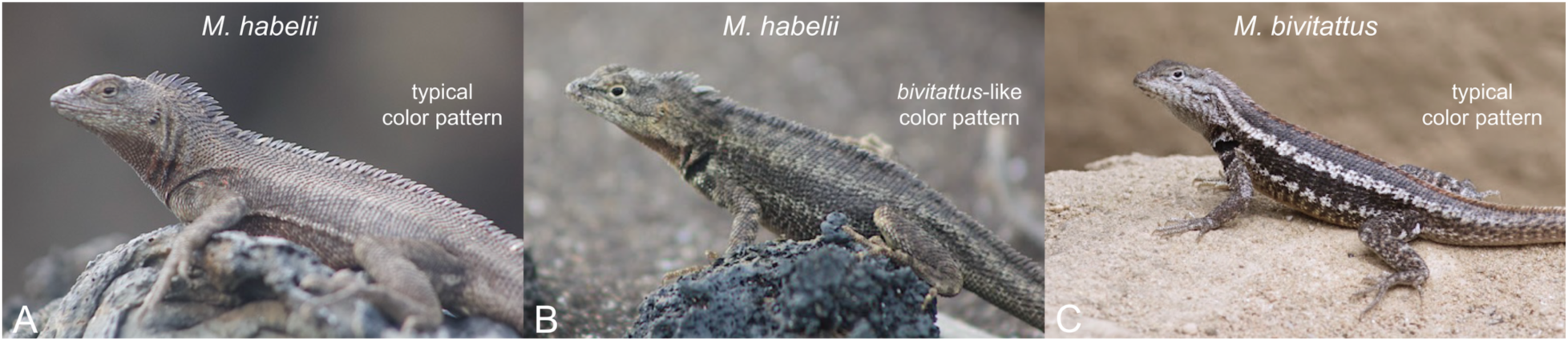
Comparison of (A) typical adult male *M. habelii* coloration to (C) typical male *M. bivittatus* coloration and (B) a male *M. habelii* with an intermediate color pattern exhibiting coloration elements of both species.

Following completion of Experiments 1 and 2, we conducted a pilot experiment with a small number of subjects to determine if the presence of an *M. bivittatus*-like shoulder epaulet was salient to *M. habelii* adult males as was shown for *M. bivittatus* subjects (see Clark et al. 2023). For these preliminary trials, we used an *M. habelii* robot that performed conspecific signature displays and that had a conspicuous shoulder epaulet painted on one shoulder. At the end of a 3-minute half-trial, a ConXim (5 kg load) remotely controlled Lazy Susan slowly turned the robot 180 degrees so that its opposite side (with the epaulet present or absent) was shown to a subject (Supplemental Video 4).

Results of this pilot experiment failed to reveal a difference in the signature display frequences of subjects in response to the presence or absence of the ocellus-like shoulder epaulet (*W* = 7.5, *P* = 0.268, *n* = 7; Supplemental Fig. S1, available online). A test for order effects did not show a difference in subjects’ signature display frequencies to the first and second stimulus (*W* = 6.5, *P* = 0.2, *n* = 7). Similarly, composite response scores did not differ due to treatment (*W* = 4.5, *P* = 0.854, *n* =7 [corrected for ties: *n* =4]; Fig. S1), and no stimulus order effects were detected (*W* = 1.5, *P* = 0.198, *n* =7 [corrected for ties: *n* =4]).

**Supplemental Figure S1.**
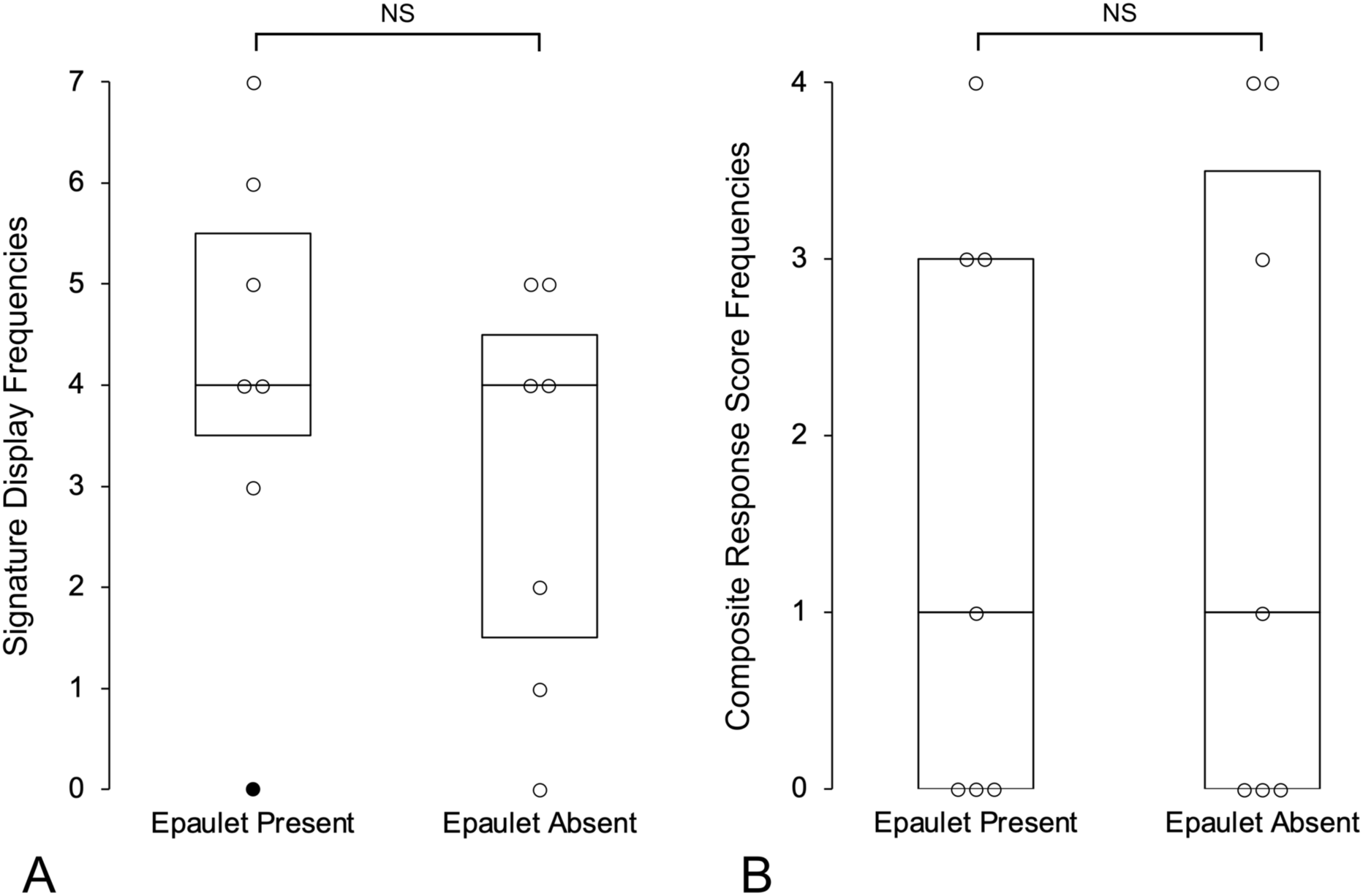
Boxplots showing *M. habelii* subjects’ responses to a robot with a conspecific adult male appearance that performed signature displays of *M. habelli* and that also had a conspicuous epaulet present on the shoulder of one side of the body. The robot was presented laterally to subjects such that only one side of the model could be seen during a half-trial. (A) Signature display frequencies from seven subjects and (B) composite response scores from the same seven subjects. Responses were tested with the Wilcoxon Matched-Pairs Signed-Rank test. Legend as in Fig. 4. NS = non-significant.

## Captions for Supplemental Videos

Supplemental Video 1.—Compilation of *Microlophus habelii* display behaviors, including (1) Signature display, (2) Two-Bob display, (3) Tongue-Touch to Substrate, (3) Rapid Reorientation, (4) Gular Expansion, (5) Displacement Jump, (6) Lateral Presentation, (7) Challenge Display (with Signature Displays).

Supplemental Video 2.— An adult male *M. habelii* exhibits gular inflation, two displacement jumps, two signature displays, attempted neck bite of the robotic model, lipsmacks and tongue-touch while performing more signature displays. These actions are followed with additional neck bite attempts and signature displays.

Supplemental Video 3.— An adult male *M. bivittatus* performs three signature displays in which the shoulder epaulet is highly visible and resembles a widening and narrowing eye, or “eyespot”.

Supplemental Video 4.—An adult male *M. habelli* responding to a robot that has an *M. bivittatus*-like epaulet present only one side of the model. The robot was placed on a remote-controlled “Lazy Susan” that rotated 180 degrees mid-trial to expose the model’s opposite side.

